# Direct Estimate of the Germline Mutation Rate in the European Spruce Bark Beetle

**DOI:** 10.64898/2026.12.09.772475

**Authors:** Anastasiia Mykhailenko, Krystyna Nadachowska-Brzyska, Dineshkumar Kandasamy, Martin N. Andersson, Wiesław Babik, Katarzyna Dudek, Julia Morales-García, Mateusz Konczal, Piotr Zieliński

**Affiliations:** Institute of Environmental Sciences, Faculty of Biology, Jagiellonian University, Gronostajowa 7, Kraków 30-387, Poland; Doctoral School of Exact and Natural Sciences, Jagiellonian University, ul. Łojasiewicza 11, Kraków 30-387, Poland; Department of Biology, Lund University, Kontaktvägen 10, Lund 223 62, Sweden; Max Planck Center Next Generation Insect Chemical Ecology (nGICE), Lund SE-223 62, Sweden; Evolutionary Biology Group, Faculty of Biology, Adam Mickiewicz University, Poznań 61-614, Poland

**Keywords:** mutation rate, mutation spectrum, bark beetle, *Ips typographus*

## Abstract

Although mutations are the ultimate source of genetic variation, direct estimates of mutation rates are overrepresented in certain taxonomic groups. This bias is particularly evident in insects: the most species-rich order, beetles (Coleoptera), is represented by only one direct mutation rate estimate. In this study, we present first direct estimate of the de novo mutation rate in, the European spruce bark beetle (*Ips typographus*), a major forest pest, known for its recurrent outbreak dynamics. Using deep (>90x) whole-genome resequencing of a large family (two parents and 69 offspring) and stringent variant filtering, we estimated a germline mutation rate of 4.55 × 10⁻⁹ per site per generation. The relatively high mutation rate as for insects, combined with the large and highly connected populations of *I. typographus*, indicates a substantial supply of new mutations potentially available for natural selection. We characterized the mutational spectrum and revealed an excess of C>T mutations. We also evaluated the impact of base quality score recalibration on mutation-rate estimation and found that it had a minor effect on the final estimates. As the first direct estimate of the mutation rate in a bark beetle and only second in beetles, our study provides a key parameter for estimating the effective population size of *I. typographus* and related species, and for reconstructing their demographic history.

## Introduction

Mutations provide the raw material for evolution and underlie all genetic variation. One of the most important parameters in population genetics and evolutionary biology is the rate at which single nucleotide de novo mutations (DNMs) occur per site per generation (μ). The mutation rate helps define the expected level of genetic diversity at drift-mutation equilibrium (π ≈ 4Neμ) and it is also used as a scaling parameter in demographic and phylogenetic inference (Ellegren & Galtier, 2016; Kimura & Crow, 1964; Wang & Obbard, 2023; H. Zhang et al., 2023). Once the mutation rate is known, for instance, it becomes possible to estimate the timing of species divergence (dos Reis et al., 2016; Zuckerkandl, 1987) or to infer the effective population size (Ne), which is crucial for understanding a species’ demographic history (Charlesworth, 2009; Lewin & Eyre-Walker, 2026; Marchi et al., 2021).

The overwhelming utility of the parameter, together with the advent of low-cost, high-throughput sequencing technologies, has greatly stimulated efforts to estimate mutation rates from pedigrees (Bergeron et al., 2023; Wang & Obbard, 2023; Yoder & Tiley, 2021). However, mutation rate estimation remains challenging, primarily due to the rarity of de novo mutations, which makes it difficult to distinguish them from genotyping errors (Bergeron et al., 2023; Burda & Konczal, 2023; Smeds et al., 2016; Yoder & Tiley, 2021). To identify rare variants, individuals must be sequenced at sufficient coverage and a well-designed, stringent bioinformatic pipeline must be applied to distinguish true de novo mutations from genotyping errors (Bergeron et al., 2022; Keightley et al., 2014; Yoder & Tiley, 2021).

Due to the aforementioned challenges, direct estimates of the mutation rate remain available for a limited number of species (Lewin & Eyre-Walker, 2026; Lynch et al., 2023; Wang & Obbard, 2023). Furthermore, these estimates are unevenly distributed across the tree of life (Lynch et al., 2023; Wang & Obbard, 2023; C. Zhang et al., 2023). Pedigree-based studies have predominantly focused on vertebrates for which dozens of species have available mutation rate estimates (Bergeron et al., 2023; Lynch et al., 2023). In contrast, relatively few estimates have been obtained for invertebrates (Lynch et al., 2023; Wang & Obbard, 2023). This taxonomic imbalance is particularly evident in Coleoptera, the most species-rich metazoan order comprising approximately 400,000 species, which remains severely underrepresented relative to its diversity (Hotaling et al., 2021; Li et al., 2025; Li et al., 2019; Wang & Obbard, 2023; Xu et al., 2026). Reflecting this gap, the first direct estimate of the germline mutation rate in beetles was only recently reported for the Colorado potato beetle (Xu et al., 2026).

The European spruce bark beetle (*Ips typographus*) is a major forest pest that has received increasing attention in recent years (Biedermann et al., 2019; Gohli et al., 2024; Grünig et al., 2026; Jian et al., 2025; Palmieri et al., 2026; Schebeck et al., 2023). Climate change and the declining health of its host tree have triggered population outbreaks, causing the destruction of several million cubic meters of spruce forest each year (Efsa et al., 2017; Tomáš Hlásny et al., 2021; T. Hlásny et al., 2021). These destructive dynamics have fueled particular interest in the species’ ecology and biology (Biedermann et al., 2019; Tomáš Hlásny et al., 2021), yet the role of genetic variation in its evolution and adaptation has remained largely unexplored until recently. Following the assembly of its genome (Powell et al., 2021), whole-genome resequencing studies have revealed that *I. typographus* possesses a remarkably complex genome architecture characterized by multiple polymorphic inversions (Mykhailenko et al., 2024; Nadachowska-Brzyska et al., 2026). Subsequent analyses of its demographic history have revealed large effective population sizes, recent population expansion and a recent divergence between populations from the southern and northern parts of its European range (Zieliński et al., 2026). However, these inferences were based on mutation rate estimates derived from *Drosophila* (Keightley et al., 2014). Given the crucial role of the mutation rate in demographic and evolutionary analyses, it is essential to obtain a species-specific estimate in order to make accurate inferences about population genomics of *I. typographus*.

Here, we present a direct estimate of the mutation rate in the European spruce bark beetle, obtained through high coverage (>90x), whole-genome resequencing of a large family of beetles. This approach allows for the robust identification of DNMs and characterization of their spectrum. We also evaluate the impact of base quality score recalibration on mutation rate estimation. Together, these data provide a reference mutation rate for bark beetles, facilitating population genetic inference in *I. typographus* and related species, and contributing to a broader understanding of mutation rate variation across lineages.

## Materials and Methods

### Sample acquisition and sequencing

The spruce bark beetle family used in this study was reared at Lund University in Sweden, following the method described by Anderbrant et al. (1985). The parent beetles were from the fifth generation of a laboratory colony, which was started with beetles collected near Asa, Sweden, in February 2021. The parent beetles and their offspring were extracted from logs and preserved in 95% ethanol, after which genomic DNA was extracted using a Wizard Genomic DNA Purification Kit (Promega). DNA concentrations were measured using a Qubit fluorometer (Thermo Fisher Scientific). A total of 71 individuals (including both parents) were included in subsequent analyses. Genomic libraries were prepared using PCR-free protocol (Illumina TruSeq DNA PCR-free) and sequenced with an Illumina NovaSeq 6000 instrument. Sequencing was performed at two facilities: Macrogen Europe (across three lanes) and Novogene (across seven lanes). The parental genomes were sequenced to an average coverage of approximately 176×, and the offspring genomes to an average coverage of 91×.

### Data preparation

The quality of the raw sequencing data was assessed using FastQC v.0.11.9 (https://www.bioinformatics.babraham.ac.uk/projects/fastqc/). Adapter and quality trimming and filtering were performed with Trimmomatic v0.39 (Bolger et al., 2014). The trimmed reads were then mapped to the *I. typographus* reference genome (Powell et al., 2021), using Bowtie2 v2.4.2 (Langmead & Salzberg, 2012). Picard’s MarkDuplicates v2.24.1 (https://broadinstitute.github.io/picard/) was used to identify and remove optical duplicate reads.

### Variant calling, filtering and candidate DNM identification

To minimise the impact of software-specific biases, variant calling and genotyping were performed using both SAMtools v1.11 (Li et al., 2009) and GATK v4.1.9.0 HaplotypeCaller followed by CombineGVCFs and GenotypeGVCFs (McKenna et al., 2010). In GATK, variants were called in gVCF mode with the -ERC BP_RESOLUTION option enabled to retain non-variant sites. These sites were then used to estimate the callable genome (CG) size. Regions containing known repetitive motifs (Powell et al., 2021) were excluded from the variant calling. Only variants called by both methods were retained, with the ‘isec’ command from BCFtools v1.11 (Danecek et al., 2021) being used to identify overlapping sites.

To enhance the accuracy of the base quality scores, we employed Base Quality Score Recalibration (BQSR), a method that adjusts base quality scores using a database of known variants (Depristo et al., 2011; Van der Auwera et al., 2013). Although BQSR has become a standard step in many genomic pipelines (Versoza et al., 2025; C. Zhang et al., 2023; Zhang et al., 2025), relatively little is known about its impact on DNM detection (Bergeron et al., 2022; Khazeeva et al., 2022). To evaluate the utility of BQSR in mutation rate estimation, we performed variant calling on two datasets: one derived from the non-recalibrated BAM files and another subjected to BQSR. Recalibration was performed using GATK BaseReclibrator and ApplyBQSR, as well as a high-confidence set of variants from a previous study (Mykhailenko et al., 2024). The same downstream filtering steps were applied to both the recalibrated and non-recalibrated datasets.

In the first filtering step, we removed indels and SNPs located within 5 bp of indels, retaining only biallelic variants. We applied hard filtering parameters as suggested by Bergeron et al. (2023), making one modification to account for differences in the range of mapping quality used by mappers (BWA vs. Bowtie2). Therefore, variants were filtered out if any of the following criteria were met: FS > 60, QD < 2, MQ < 30, SOR > 3, MQRankSum < −12.5 and ReadPosRankSum < −8. Next, we applied filters to individual genotypes, retaining only those of high quality (GQ ≥ 80) with coverage in between half and twice the individual’s average. We limited the list of candidate DNMs to variants representing cases where a heterozygous offspring was born to homozygous reference allele parents (Bergeron et al., 2022). To reduce the possibility of false positives due to genotyping errors or parental mosaicism, we considered a parental genotype to be a homozygote only if no more than three reads supported the alternative allele (AD ≤ 3). This threshold was used to account for the high coverage of parents (1-2% of parental coverage). Finally, a variant was considered a candidate DNM if: 1) at least one offspring was genotyped as heterozygous, and 2) no more than 20% of genotypes among offspring were missing at this position. To reduce the false positive rate among candidate DNMs, we retained only those genotypes with an allelic fraction (AF) between 0.2 and 0.8 (Bergeron et al., 2022).

### Curation and validation of candidate DNMs

Candidate DNMs may be false positives resulting from misgenotyped parental heterozygotes, or from misaligned reads in the offspring or parents (Keightley et al., 2014; Keightley et al., 2015; Pfeifer, 2017; Smeds et al., 2016). To filter out such candidates, all putative DNMs were visually inspected first in the parental samples alignments. Once both parents had been confirmed as homozygotes, inspection of the offspring was performed. Visual assessment was performed using Tablet v1.21.02.08 (Milne et al., 2013). We consider visual inspection of alignment files to be necessary, as certain reads may be filtered out automatically prior to variant calling, which could result in misgenotyping some individuals. For example, the GATK engine’s read filters require that a read does not start or end with deletions (with or without preceding soft clips), and does not contain consecutive deletion/insertion operators (Figure S1). Therefore, in cases where the GATK genotyped a site as homozygous in the parents but visual inspection of the alignment file revealed more than three reads supporting an alternative allele in at least one parent, we reclassified this as a misgenotyped heterozygous site and removed the variant in question from the candidate DNM list (Figure S1). Candidate loci located in regions showing more than two distinct haplotypes in a single individual were also excluded from further analyses, as such patterns suggest incorrect mapping or postzygotic mutations in the offspring (Figure S2, S3, Porubsky et al., 2025). This manual curation resulted in a final list of candidate DNMs, which were then subjected to Sanger sequencing based validation.

To validate the final set of candidate DNMs and estimate the false discovery rate (FDR), Sanger sequencing was performed for regions harbouring all putative mutations (Bergeron et al., 2022). Primers were designed using the reference genome sequence, covering 500 bp around each candidate DNMs using Primer3 v2.6.0 (Untergasser et al., 2012). The PCR products ranged in length from 250 to 357 bp and were all amplified under identical conditions (Table S1). The resulting chromatograms were visualized using 4Peaks v1.8 (Griekspoor & Groothuis, 2005) available from https://nucleobytes.com/4peaks/. Candidates showing two distinct peaks representing heterozygous genotypes were validated as true DNMs.

### Callable genome estimation

The callable genome was defined as the set of sites that met the following criteria: 1) both parents were homozygotes for the reference allele, and 2) genotype coverage and quality (GQ) were within the thresholds applied to variant sites. Sites that did not meet the variant filtering criteria were also excluded from the callable set.

### Estimation of the mutation rate

We estimated the mutation rate using the approach, described by Burda and Konczal (2023). This approach incorporates information about candidate DNMs that could not be validated by Sanger sequencing despite two rounds of primer design and PCR amplification. To account for this, we added the number of unvalidated candidates adjusted for the false discovery rate (FDR), to the number of confirmed DNMs (Burda & Konczal, 2023). As several DNMs were located on the X chromosome, we calculated a weighted mutation rate that accounted for the difference in the number of callable sites between the autosomes and the X chromosome, as described by Campbell et al. (2021). Since X-linked DNMs in male offspring are genotyped as homozygous variants and therefore do not meet the filtering criteria for heterozygous DNMs, only the callable X-linked sites in female offspring were considered. The formula used to estimate the mutation rate was as follows:

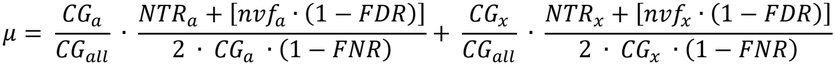

where *CG_all_* represents the total number of callable sites across all individuals, *CG_a_* and *CG_x_* represent the callable sites on the autosomes and the X chromosome in female offspring, respectively. *NTR_a_* and *NTR_x_* denote the number of confirmed de novo mutations on the autosomes and the X chromosome, respectively. Finally, *nvf_a_* and *nvf_x_* refer to the number of candidate DNMs on the autosomes and the X chromosome, respectively, that could not be validated by Sanger sequencing. The FDR was calculated by dividing the number of candidate DNMs that turned out to be false positives by the total number of candidate DNMs that were successfully sequenced and validated as either true or false positives (Burda & Konczal, 2023). The false negative rate (FNR) was obtained using two approaches. In the first method, the FNR was calculated as the proportion of homozygous offspring genotypes assigned to parents that were genotyped as alternative homozygotes (1/1×0/0), since all offspring from such a cross should be heterozygotes (parent-offspring inconsistency method). The second method estimated the FNR using the empirical distribution of the alternative to reference read depth (allelic fraction, AF) of true heterozygous genotypes, i.e. sites genotyped as alternative homozygous in parents and heterozygous in all offspring (Bergeron et al., 2022). In this method the FNR was the proportion of genotypes falling outside the AF range used for variant filtering (0.2 to 0.8, AF method). The confidence intervals for the mutation rate were calculated according to the Poisson distribution, with the normal approximation assumption, as described by Burda and Konczal (2023).

### Analysis of DNM spectrum

We estimated the mutation rates for the two bioinformatic pipelines (with and without BQSR) separately. We characterized the mutation spectrum among DNMs, their transition-to-transversion ratio, and AT bias ratio. To test for disproportionate occurrence of DNMs at certain nucleotides relative to their frequency in the genome, we classified all DNMs as originating from either C(G) or A(T) sites (collapsing mutations onto a pyrimidine reference, i.e. A↔T and C↔G), and compared this to the expected proportion of callable sites using a binomial test. Furthermore, we examined whether mutations originating at C(G) sites were biased towards C>T (G>A) transitions relative to the alternative outcomes (C>A (G>T) and C>G (G>C)). Using a one-sided binomial test, we investigated whether the proportion of C>T (G>A) transitions was greater than the null expectation of one-third, corresponding to equal probabilities for three possible mutation types. To assess the distribution of C>T (G>A) transitions with respect to CpG sites we performed a permutation test. We generated 1,000 random datasets by assigning the observed number of C>T (G>A) transitions to randomly selected callable C(G) sites in the genome. For each generated dataset, we counted the number of mutations located within CpG sites, to build empirical null distribution. The real observed counts were then compared with these resulting null distribution. To assess the frequency of recurrent mutations, we examined whether any DNMs were present in the set of SNPs obtained from 312 samples previously re-sequenced from 23 natural populations distributed across the European species range (Zieliński et al., 2026).

## Results

### De novo mutations and mutation rate estimates across pipelines

Using deep whole-genome resequencing of a bark beetle family comprising 69 offspring, we identified 59 candidate de novo mutations (DNMs). Both bioinformatic pipelines (with and without BQSR), yielded highly concordant results (56 and 57 candidate DNMs, respectively) with 54 candidate DNMs shared between the two pipelines. The number of candidate DNMs identified as false positives in Sanger sequencing was also similar, four and three for the BQSR and non-BQSR pipelines, respectively. Three DNMs, detected by both pipelines, could not be validated by Sanger sequencing because PCR amplification yielded multiple products. Therefore, we confirmed 49 DNMs identified with the BQSR pipeline and 51 DNMs identified with the non-BQSR pipeline, with 48 DNMs shared between the two pipelines (Table S2, S3). The estimated per site per generation mutation rates were: 4.33 × 10⁻⁹ (± 1.17 × 10⁻⁹) for the BQSR pipeline and 4.55 × 10⁻⁹ (± 1.21 × 10⁻⁹) for the non-BQSR pipeline. FDR was higher for the BQSR pipeline (0.075 vs. 0.056). The two approaches used to estimate FNR provided comparable results for the two pipelines. The parent-offspring inconsistency method produced the same FNR estimate of 0.002 for both pipelines, whereas the AF-based approach produced FNR estimates of 0.013 and 0.015 for the BQSR and non-BQSR pipelines, respectively (Figure S4). A higher FNR estimate was used for mutation rate estimation as a conservative correction for potential false-negative variant calls. The callable portion of the genome differed by only 0.8% between pipelines (87.8 and 87.1 Mb for the BQSR and non-BQSR pipelines, respectively).

### DNM characteristics and spectra

We assessed the DNM spectra for both pipelines (Figure 1, Figure S5). However, we focused further on the results provided by the pipeline that did not apply BQSR, since these had a lower FDR and a very similar FNR to those provided by the pipeline that applied recalibration. Forty-nine (96%) DNMs occurred in a single offspring only, and one DNM was shared between two and one between four siblings (Table S2). Three (6%) of the DNMs were located on the X chromosome (IpsContig9, Table S2), which was not different from the random expectation (two-sided binomial test, p = 0.463). Fourteen DNMs (27%) were located in the coding sequences (CDS, Table S2). This was also not significantly different from the expected number of DNMs in CDSs (two-sided binomial test, p = 0.149). We identified three DNM pairs which were located in close proximity (1-24 bp apart, Table S2). In the mutational spectrum we identified 29 transitions (Tr; 57%) and 22 transversions (Tv; 43%; Table S2). The opportunity corrected transition to transversion ratio (Tr/(Tv/2)) was 2.64. When mutations were collapsed to a pyrimidine reference, it was found that C>T (G>A) transitions were the most common (22/51; 43%) followed by T>A (A>T) transversions (8/51; 16%; Figure 1, Table S2). The mutational AT bias, calculated as C(G)>T(A) / T(A)>C(G) equalled 2.6. Among 51 DNMs, 33 (65%) originated at C(G) sites. This proportion is significantly higher than that expected based on the GC content of the callable genome (34%; one-sided binomial test, p=1.026×10⁻^5^). Restricting the analysis further to the 33 DNMs originating at C(G) sites revealed that 22 of these (67%) were C>T (G>A) transitions. This proportion was significantly higher than that expected under the assumption of equal probabilities of one third (one-sided binomial test, p = 0.93×10⁻^4^). No C>T (G>A) enrichment or depletion was observed at CpG sites (two per 22 C>T (G>A) transitions; permutation test p = 0.24). Four DNMs (8%) were polymorphic in the previously resequenced population genomic dataset, which is similar to what could have been expected by chance (binomial test, p = 0.21) given that 4.7% of callable sites were variable in the population dataset.

**Figure 1.**
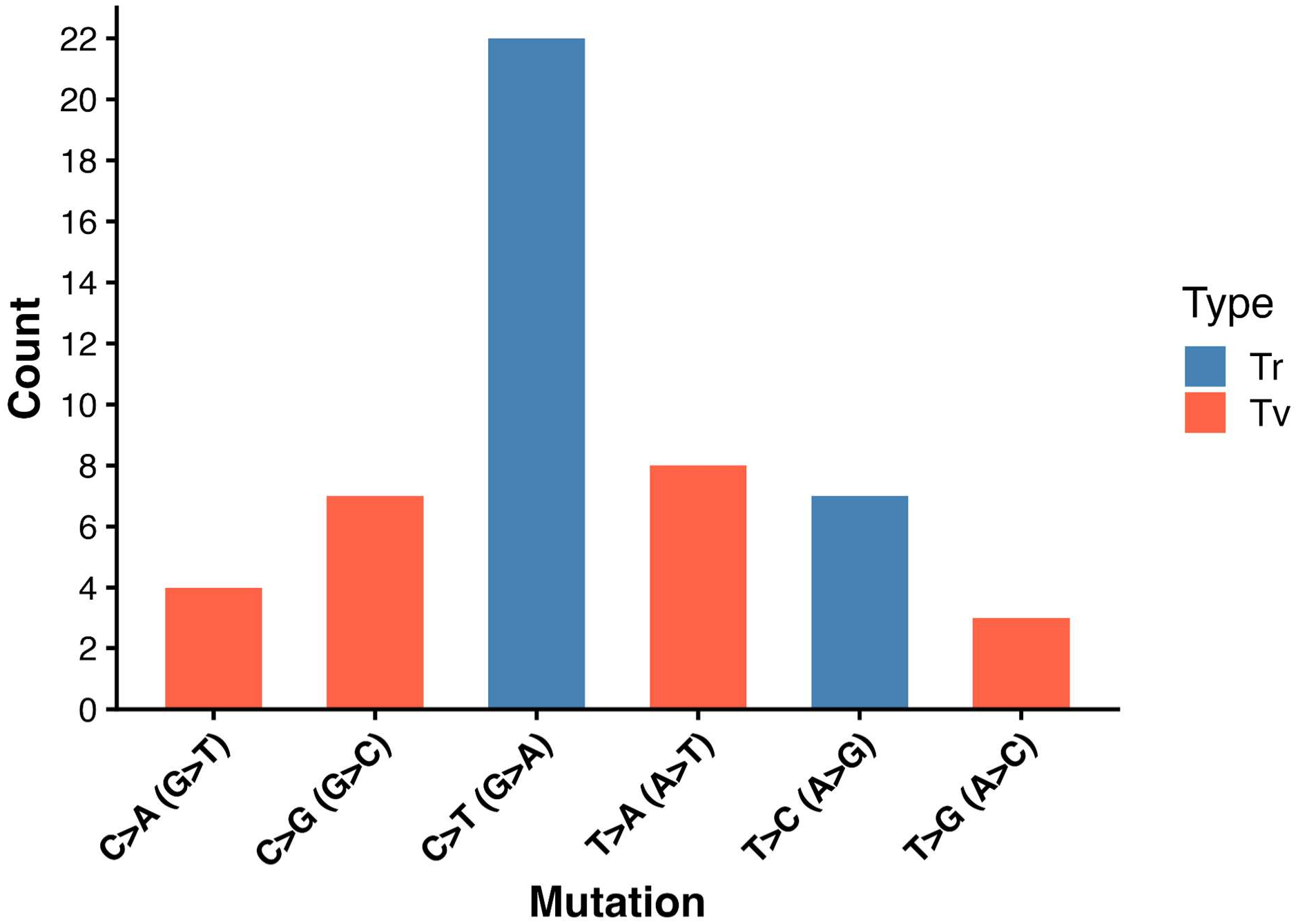
The folded mutation spectrum (collapsing mutations onto a pyrimidine reference, i.e. A↔T and C↔G) of the identified DNMs, resulted from the non-BQSR pipeline. In blue are Transitions (Tr) are in blue and transversions (Tv) are in red.

## Discussion

We present the first direct estimate of the spontaneous mutation rate in the European spruce bark beetle (*Ips typographus*). This is the second such estimate reported for beetles and one of only thirteen estimates currently available for insects (Krasovec, 2021; Liu et al., 2017; Lynch et al., 2023; Wang et al., 2023; Wang & Obbard, 2023; Xu et al., 2026). This estimate was obtained through deep whole-genome resequencing (>90× coverage) of a large pedigree consisting of two parents and 69 offspring. The estimated de novo mutation rate is 4.55 × 10⁻⁹ mutations per site per generation. This falls within the range reported for insects (0.3–5.8 × 10⁻⁹; Wang & Obbard, 2023; Xu et al., 2026) but is one of the higher estimates reported to date. Interestingly, the relatively high mutation rate in *I. typographus* is not accompanied by an exceptionally high recombination rate (4.9 cM/Mb; Nadachowska-Brzyska et al., 2026). This is consistent with evidence from bees suggesting that the recombination rate is unlikely to be a major determinant of variation in the mutation rate (Liu et al., 2017).

The extensive body of ecological, life-history, and genomic information available for *I. typographus* enables us to estimate the scale of the mutation supply to beetle populations. Given the estimated mutation rate, and a haploid genome size of 237 Mb, we expect 2.15 de novo single nucleotide mutations in each diploid offspring. As approximately 30 Mb of the *I. typographus* genome comprises coding sequences (Powell et al., 2021), we expect 0.27 new mutations to occur within coding sites per diploid genome (0.2 observed in the analysed offspring). Assuming that a single female lays an average of 47 eggs in a single brood (Resnerová et al., 2022), this equates to approximately 12.7 new mutations in coding sequences across her offspring. Notably, bark beetle females often re-emerge after producing their first brood and produce sister broods, thereby increasing the influx of new mutations into populations (Wermelinger & Seifert, 1999). Furthermore *I. typographus* can complete up to three generations per year (Wermelinger & Seifert, 1999). The potential scale of this mutational input is particularly apparent when considered at the population level during an epidemic phase (outbreak). Based on conservative assumptions of 1000 offspring per square metre of bark (Schroeder et al., 2025; Weslien & Regnander, 1990), 10 m^2^ of suitable bark per tree (a 30 cm diameter tree with a 10-metre stem), and 300 trees per hectare (Kärenlampi, 2019; Olofsson et al., 2023; Pretzsch, 2005), we estimate that, within a hectare of infested spruce forest, beetles may produce 3 million offspring per generation. At our estimated mutation rate, this equates to approximately 810,000 new mutations within coding sequences. Therefore, in an area of less than fifty hectares of spruce forest, the expected number of new mutations in coding sequences would be comparable to the total number of coding sites in the *I. typographus* genome. Importantly, this area represents only a small spatial scale relative to the geographic extent over which *I. typographus* populations remain weakly structured and highly connected (Ellerstrand et al., 2022; Mayer et al., 2015; Mykhailenko et al., 2024; Zieliński et al., 2026). Thus, the mutational input generated across much larger geographic regions may contribute to a shared pool of genetic variation available to selection. Even if a novel advantageous allele is lost early on due to stochastic processes while it is still rare, the high influx of new mutations makes its reappearance likely, reducing both the waiting time for its appearance and the extent to which adaptation is constrained by stochastic loss of new mutations. However, high mutation supply does not necessarily alleviate constraints on adaptations requiring multiple mutational steps, particularly when these involve epistatic interactions among mutations.

Comparing de novo mutations identified in our pedigree with population-level data revealed four genomic sites at which mutations were co-observed. This provides empirical support that mutational events in *I. typographus* can repeatedly arise at the same genomic locations. Such recurrent mutational input could favour soft selective sweeps over hard selective sweeps, particularly for adaptations with large mutational target sizes (Messer & Petrov, 2013). The combination of high mutational input, large population sizes and extensive connectivity may make *I. typographus* a particularly promising system for investigating the role of soft selective sweeps in adaptation. At the population level, high mutational input provides a virtually continuous source of genetic variation - the raw material for selection - and may facilitate rapid evolutionary responses to changing environmental conditions. From an applied perspective, this high mutational input may facilitate evolutionary responses to new selective pressures imposed by pest-management strategies, including insecticides and emerging RNAi-based control approaches (Emanuel & Petr, 2025; Singh, 2026).

### Spectrum and distribution of DNMs

The mutational spectrum of *I. typographus* is characterized by a predominance of C>T (G>A) transitions (Figure1) and an excess of mutations originating at GC sites. This predominance could reflect the spontaneous deamination of methylated cytosines (Bellacosa & Drohat, 2015; Lutsenko & Bhagwat, 1999; Nabel et al., 2011), a mutational mechanism observed in various species (Mugal & Ellegren, 2011; Ossowski et al., 2010; Ramos-Almodóvar et al., 2026; Schorderet & Gartler, 1992). Given that DNA methylation levels vary substantially among insect orders and even among species within orders, including Coleoptera (Bewick et al., 2017), methylation-related mutagenesis is a plausible explanation. However, its role in *I. typographus* remains unknown. Nonetheless, we found no evidence of an enrichment of C>T (G>A) mutations at CpG sites, suggesting that methylation-dependent mutagenesis is unlikely to be the primary driver of the observed AT mutational bias. A similar excess of C>T mutations has been observed in mutation accumulation lines of *Drosophila melanogaster*, in which methylation is absent (Assaf et al., 2017; Bewick et al., 2017). This supports the idea that cytosines may be intrinsically more susceptible to mutation (Assaf et al., 2017; Bewick et al., 2017; Nabel et al., 2011). The mutational spectrum of *I. typographus* is consistent with patterns described across diverse insect taxa, where transitions generally outnumber transversions and mutations originating at GC sites contribute disproportionately to the overall spectrum of mutations (Assaf et al., 2017; Liu et al., 2017; Xu et al., 2026).

The observed mutational bias predicts a shift in genomic composition towards AT, with an expected GC content of approximately 28% at mutational equilibrium (GCeq = AT>GC/(AT>GC + GC>AT)) (Assaf et al., 2017; Mugal et al., 2015). However, the observed GC content of the callable and whole genomes is substantially higher (34% and 35%, respectively), suggesting that mutational pressure alone cannot account for the genomic base composition. Notably, the elevated GC content of coding sequences (CDS; 42%) cannot explain the discrepancy by itself, as CDS account for only 13% of the genome. Even the portion of the genome outside CDS has a GC content of approximately 33%. This discrepancy suggests that other evolutionary processes counteract the AT-biased mutational pressure. One possible mechanism is GC-biased gene conversion, whereby G and C alleles are favoured over A and T alleles during meiosis (Duret & Galtier, 2009; Mugal et al., 2015; Romiguier & Roux, 2017). This process appears to influence GC content in many insect genomes (Kyriacou et al., 2024).

We identified three pairs of DNMs separated by only 1–24 bp, which suggests clustered mutational events. These are unlikely under the assumption of homogeneous substitution rates. However, mutation clusters have been reported in a variety of organisms and are typically considered to be indicative of localized mutational processes, such as the transient activity of error-prone DNA polymerases, localized DNA damage, or mutagenic DNA repair (Assaf et al., 2017; Harris & Nielsen, 2014; Lynch et al., 2023; Schrider et al., 2011; Terekhanova et al., 2013). The occurrence of clustered DNMs in *I. typographus* is therefore consistent with localized mutational processes being a general feature of spontaneous mutagenesis across diverse taxa.

Overall, the results of this study suggest that the mutational processes shaping the genome of the European spruce bark beetle are similar to those described in other insects, despite its deep evolutionary divergence from the insect groups for which mutation-rate estimates and mutational spectra are currently available (Assaf et al., 2017; Liu et al., 2017; Xu et al., 2026).

### The impact of bioinformatic pipelines on mutation rate estimates

Although direct, pedigree-based estimates are essential for understanding the evolutionary and mechanistic drivers of mutation, as well as the estimating of effective population sizes (N_e_), methodological factors can make mutation rate estimates difficult to compare. For instance, discrepancies in the final estimates can result from differences in the bioinformatic pipelines employed for DNM detection (Bergeron et al., 2022). Bergeron et al. (2022) demonstrated that changes in mapping, variant calling and filtering criteria can lead to differences in the estimated mutation rate of almost twofold when analysing the same pedigree dataset. Such variation hinders cross-study comparisons and highlights the need for standardized pipelines. To increase the comparability of the reported mutation rates, we followed the guidelines published by Bergeron et al. (2022), and reported all changes applied to the bioinformatic pipeline. As Bergeron et al. (2022) pointed out, base quality score recalibration (BQSR) is widely used and generally accepted as the best practice (Van der Auwera et al., 2013). However, its impact on the final set of DNMs has not yet been studied. Therefore, we tested whether using BQSR improves estimation quality by reducing the false discovery rate (FDR) and the false negative rate (FNR). Both bioinformatic pipelines (with and without BQSR), identified a highly concordant set of candidate DNMs. Accordingly, both pipelines produced very similar mutation rate estimates, with largely overlapping confidence intervals. However, the pipeline that did not apply BQSR produced a lower FDR, while the FNRs were comparable between the two approaches. We therefore favour the estimate provided by the pipeline that did not apply BQSR, although we acknowledge that the difference in FDR was primarily due to one additional DNM being negatively validated in the BQSR pipeline. It is important to note that the high sequencing coverage used in this study may have reduced the differences between the pipelines, given that the BQSR has a minimal impact on variant discovery in high-coverage data (Tian et al., 2016). Accordingly, our results suggest that BQSR may have a minor effect on DNM detection in high-coverage data.

### The implications of the mutation rate for demographic inference

Knowing the species-specific mutation rate (μ) allows us to use nucleotide diversity (π) to estimate the long-term effective population size (Nₑ), as π reflects the population mutation rate parameter (θπ ≈ 4Nₑμ). Using the mutation rate estimated in this study (4.55 × 10⁻⁹) and the previously estimated genome wide nucleotide diversity (π = 0.0062; Mykhailenko et al., 2024), we calculated the long-term Nₑ of *Ips typographus* to be approximately 341,000. While this estimate is broadly consistent with previous demographic analyses (Zieliński et al., 2026), it is 1.36 times larger than the ancestral population size inferred in that study (∼250,000). However, this discrepancy is not unexpected, as the assumption of mutation–drift equilibrium is likely violated due to the species’ recent demographic expansion. Evidence of this expansion comes from the negative Tajima’s D reported by Mykhailenko et al. (2024), as well as from the demographic models indicating a recent population growth to a size of around one million (Zieliński et al., 2026). Previous demographic analyses relied on the mutation rate of *Drosophila melanogaster* (Keightley et al., 2014), which is 39% lower than our direct estimate (2.8 × 10⁻⁹ versus 4.55 × 10⁻⁹, respectively). Consequently, the population sizes and divergence times estimated by Zieliński et al. (2026) for the two genetic groups may be overestimated. Nevertheless, even if the estimates differ quantitatively, this should not affect the relationship between estimates obtained from different datasets or relative comparisons between genetic groups. Knowing the species-specific mutation rate should also allow for more precise scaling of demographic parameters for the European spruce bark beetle and related species in the future. However, such inferences should always be interpreted with caution, given that mutation-rate estimates can differ substantially even within a single species (Schrider et al., 2013; Sharp & Agrawal, 2016; Wang et al., 2023).

## Conclusions

Based on deep (>90×) whole-genome sequencing of a pedigree comprising two parents and 69 offspring, we provide the first direct estimate of the spontaneous mutation rate in the European spruce bark beetle, *Ips typographus*. With an estimated mutation rate of 4.55 × 10⁻⁹ mutations per site per generation, this species has one of the higher values reported for insects. This provides a basis for scaling demographic parameters and interpreting the evolutionary history of *I. typographus*. Together with the large and highly connected populations of this species, this relatively high mutation rate generates a substantial supply of new mutations. More broadly, this combination makes *I. typographus* a promising system for investigating the role of recurrent mutations in adaptation. The mutational spectrum of *I. typographus* was dominated by C>T (G>A) transitions, showing an overall AT mutational bias that is broadly consistent with patterns reported in other insects. Furthermore, our comparison of variant-calling pipelines shows that applying BQSR had little effect on the estimated mutation rate. In fact, the pipeline without BQSR resulted in a lower false discovery rate. Therefore, the pipeline without BQSR was selected for de novo mutation detection in this dataset.

## Acknowledgments

We thank the members of the Genomics and Experimental Evolution Group at the Jagiellonian University for their help in improving this manuscript. This work was funded by the Polish National Science Center 2021/41/N/NZ8/01382 grant to A.M.

## Author contributions

A.M., K.N.B and P.Z. designed the study and wrote the manuscript. D.K. and M.N.A. bred beetles in the laboratory. A.M. and P.Z. performed the main analyses. W.B. designed primers for Sanger validation, J.M.G, M.K. and W.B. helped with data interpretation and provided feedback on all manuscript versions. All authors read and approved the final version of the manuscript.

## Data archiving

All DNA sequences have been deposited in the National Centre for Biotechnology Information Sequence Read Archive under BioProject ID PRJNA1313600.

## Ethics Statement

This study involved *Ips typographus* specimens reared at Lund University. No ethical approval was required for this study.

## Figure legends

