## Supplementary materials for "Direct Estimate of the Germline Mutation Rate in the European Spruce Bark Beetle"


#### Supplementary Figures

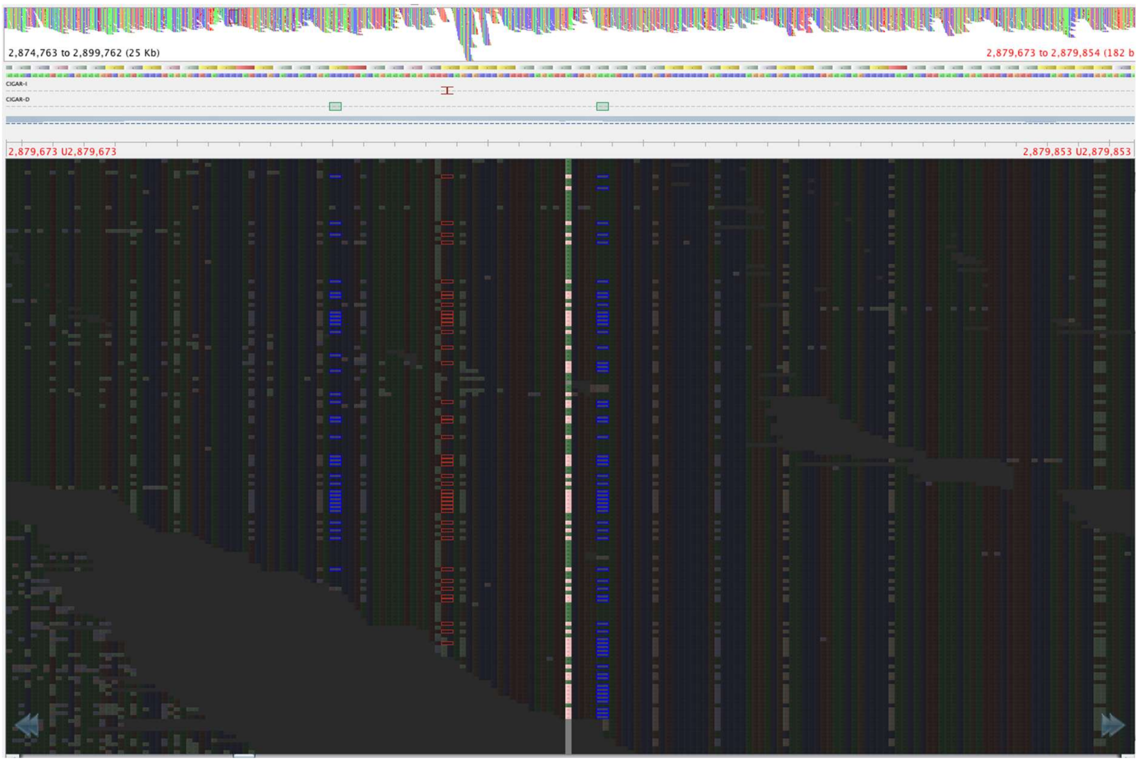


**Figure S1**. This image shows a read alignment visualisation in Tablet, focusing on a region containing a DNM candidate. This illustrates a misgenotyped heterozygous site (A/G instead of A/A) in a parent, which is highlighted in a bright colour. The expected A/A genotype, as identified by the GATK pipeline, should appear as a solid green column of A bases. However, the clear presence of approximately 50% pink G bases indicates a genotyping error at this position.

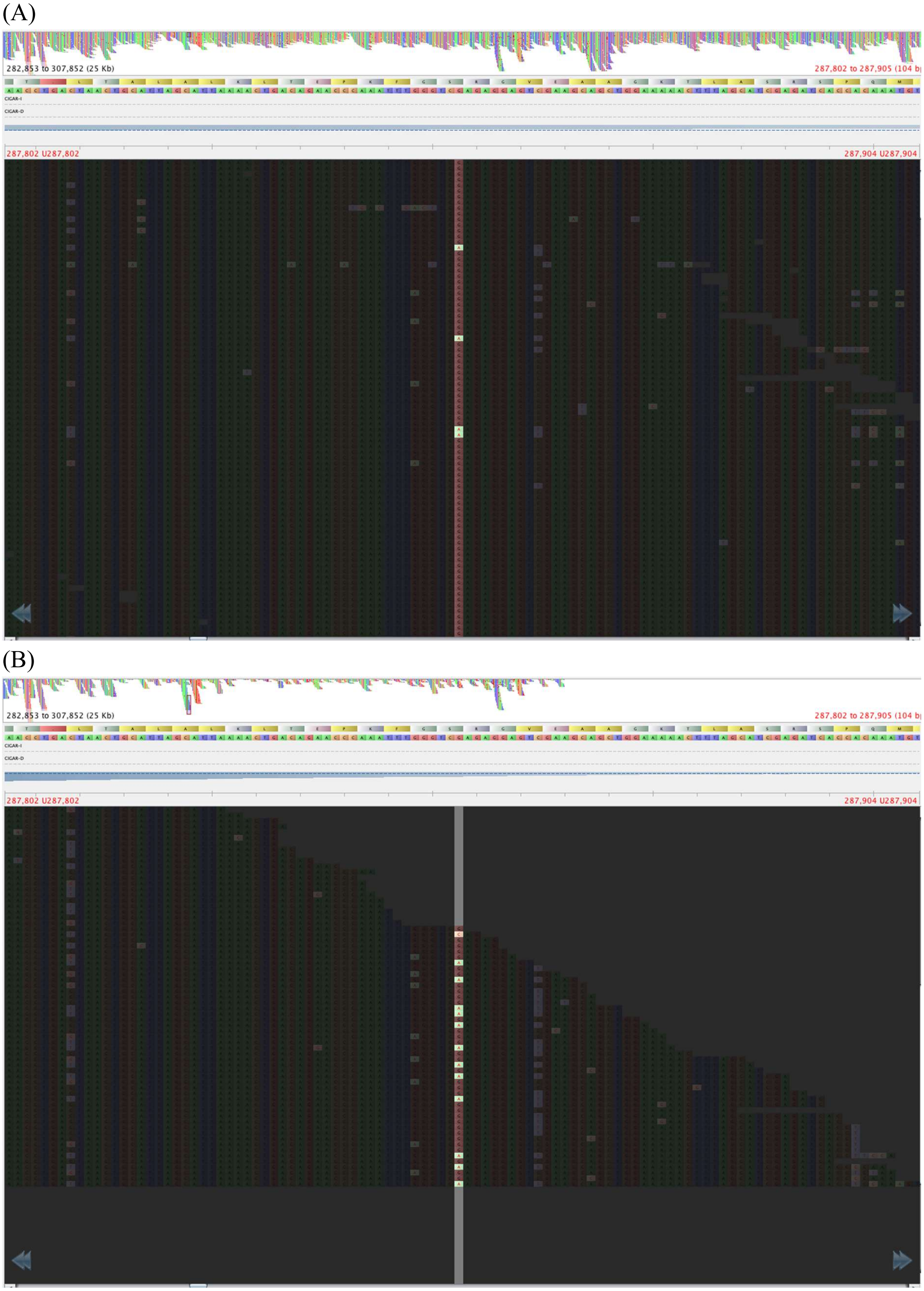


**Figure S2**. This image shows a read alignment visualisation in Tablet, focusing on a region containing a DNM candidate. It illustrates the misaligned reads present in both parent (A) and the offspring (B). The target site is highlighted in bright colours. Note the base patterns of the surrounding heterozygous sites (9 bp to the right and 5 bp to the left). Combined with the target site, there are more than two haplotypes in the area. This means that the alternative nucleotides from the target and neighbouring sites sometimes pair with each other, and sometimes do not. This indicates misalignment and/or the potential collapse of nearly identical regions.

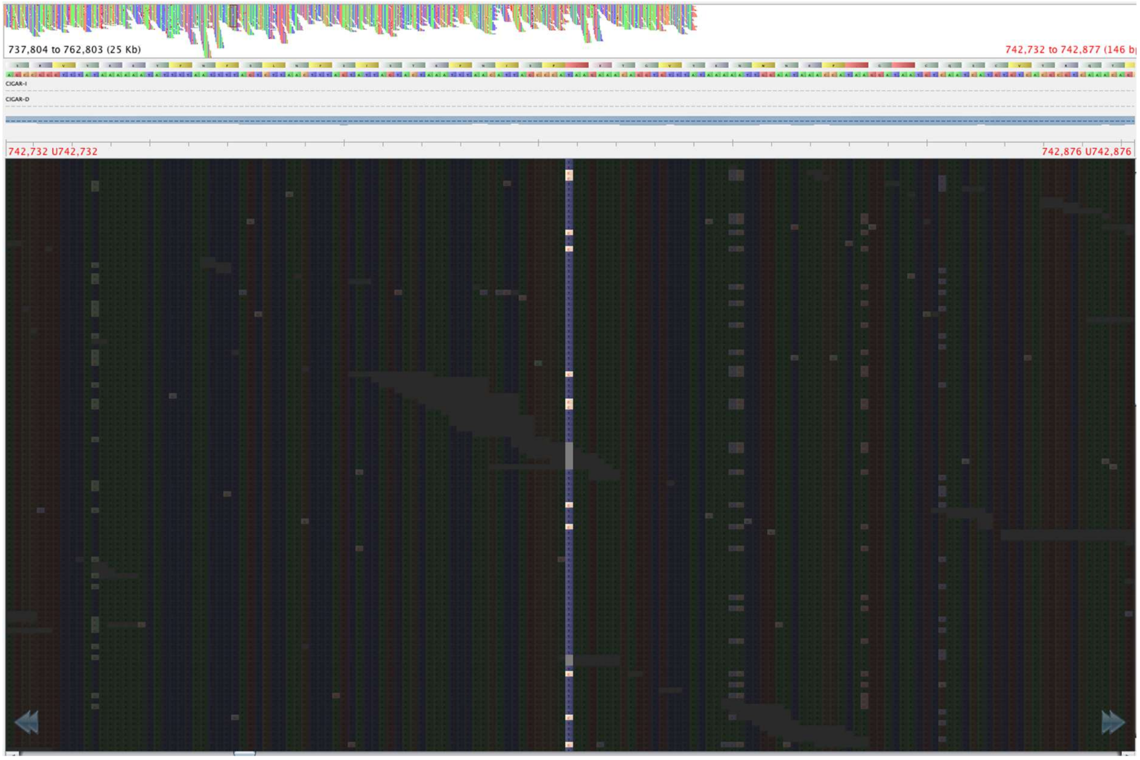


**Figure S3.** This image shows a read alignment visualisation in Tablet, focusing on a region containing a DNM candidate. It illustrates misaligned reads present in the offspring. The target site is highlighted in bright colours. Note the base patterns of the surrounding heterozygous sites. Combined with the target site, there are more than two haplotypes in the area. Sometimes, the alternative nucleotides from the target and neighbouring sites are paired with each other, and sometimes they are not. This indicates misalignment and/or the potential collapse of nearly identical regions.

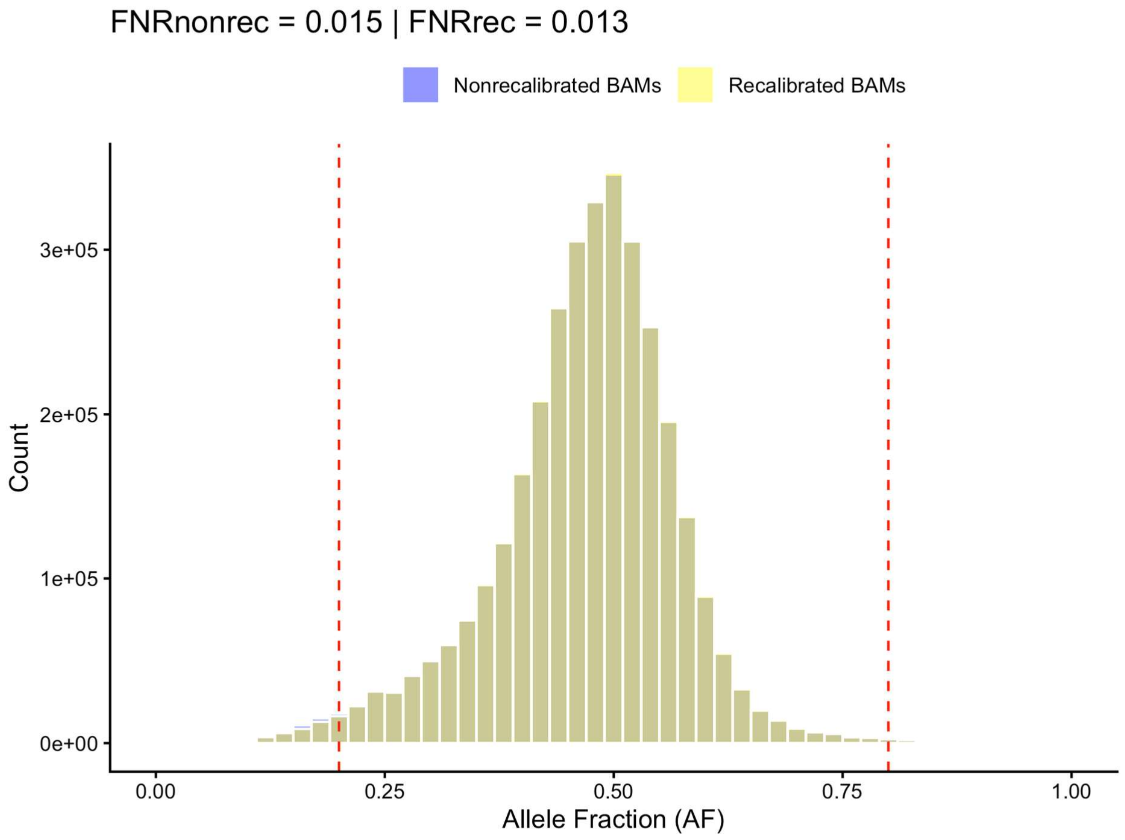


**Figure S4.** Distribution of allele fraction (AF) values from true heterozygous genotypes. The AF values from genotypes retrieved from non-recalibrated data are shown in blue, while the AF values from genotypes retrieved from recalibrated BAMs are shown in yellow. The overlapping AF values are shown in light green (the majority of values). At the top are the false negative rates calculated for both pipelines. “FNRnonrec” is the FNR value calculated from non-recalibrated data and “FNRrec” is the FNR value calculated from recalibrated data.

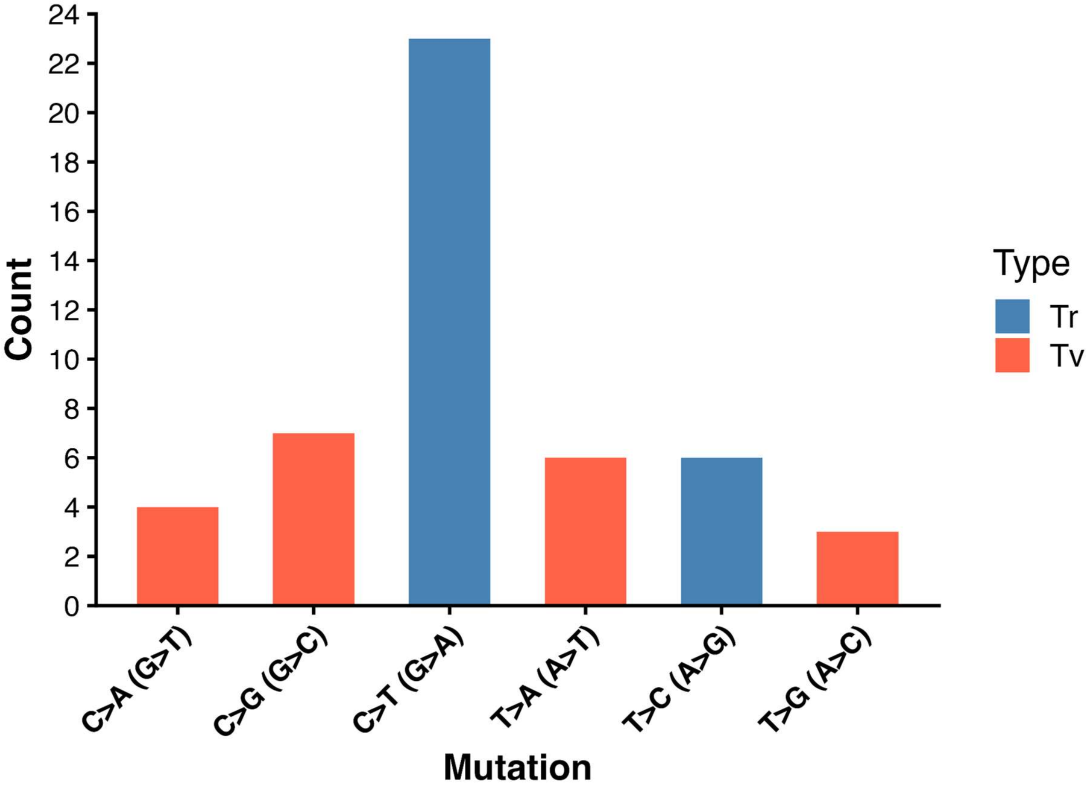


**Figure S5**. The folded mutation spectrum (collapsing mutations onto a pyrimidine reference, i.e. A↔T and C↔G) of the identified DNMs, resulted from the BQSR pipeline. In blue are Transitions (Tr) are in blue and transversions (Tv) are in red.

### Supplementary Tables

**Table S1.** The PCR program used for fragment amplificaiton for Sanger sequencing.

| Temperature (°C) | Time (min:sec) | Number of cycles |
| --- | --- | --- |
| 95 | 15:00 | 1 |
| 95 | 00:30 | 3 |
| 62 | 01:30 | 3 |
| 72 | 00:25 | 3 |
| 95 | 00:30 | 5 |
| 60 | 01:30 | 5 |
| 72 | 00:25 | 5 |
| 95 | 00:30 | 5 |
| 58 | 01:30 | 5 |
| 72 | 00:25 | 5 |
| 95 | 00:30 | 15 |
| 55 | 01:30 | 15 |
| 72 | 00:25 | 15 |
| 95 | 00:30 | 5 |
| 52 | 01:30 | 5 |
| 72 | 00:25 | 5 |
| 95 | 00:30 | 2 |
| 50 | 01:30 | 2 |
| 72 | 00:25 | 2 |
| 72 | 07:00 | 1 |
| 8 | - | 1 |

**Table S2.** DNMs obtained from the pipeline using non-recalibrated alignment files.

| Contig | Position | Number of individuals | Reference / Mutated | Region |
|---|---|---|---|---|
| IpsContig1 | 1984435 | 1 | C/T | intron |
| IpsContig1 | 6705971 | 1 | C/G | intron |
| IpsContig1 | 10124752 | 1 | G/A | intergenic |
| IpsContig1 | 11819522 | 1 | C/A | intergenic |
| IpsContig1 | 15846058 | 1 | T/C | intron |
| IpsContig1 | 16207793 | 1 | T/C | intron |
| IpsContig2 | 768925 | 4 | T/G | intron |
| IpsContig2 | 3448198 | 1 | G/A | intergenic |
| IpsContig2 | 8596357 | 1 | A/G | intergenic |
| IpsContig2 | 12444526 | 1 | G/A | intron |
| IpsContig2 | 12946877 | 1 | C/T | CDS |
| IpsContig3 | 3504700 | 1 | C/A | CDS |
| IpsContig4 | 8042684 | 1 | A/G | CDS |
| IpsContig4 | 12298366 | 1 | C/T | intron |
| IpsContig5 | 1965670 | 1 | C/T | CDS |
| IpsContig5 | 2867757 | 1 | G/A | CDS |
| IpsContig5 | 4136305 | 1 | G/C | intron |
| IpsContig5 | 7634356 | 1 | T/G | CDS |
| IpsContig5 | 7787941 | 1 | G/A | intron |
| IpsContig5 | 9949563 | 1 | G/A | intron |
| IpsContig6 | 6058328 | 1 | G/A | CDS |
| IpsContig7 | 1178928 | 1 | A/T | intron |
| IpsContig7 | 1516709 | 1 | C/T | intron |
| IpsContig7 | 7553926 | 2 | T/C | intron |
| IpsContig8 | 2060895 | 1 | G/C | intron |
| IpsContig8 | 7321227 | 1 | G/T | intergenic |
| IpsContig9 | 541132 | 1 | C/T | 3UTR |
| IpsContig9 | 3271799 | 1 | T/G | intergenic |
| IpsContig9 | 6858562 | 1 | C/T | intergenic |
| IpsContig10 | 4385976 | 1 | G/T | intron |
| IpsContig11 | 1734687 | 1 | T\|A | CDS |
| IpsContig11 | 1734688 | 1 | A\|G | CDS |
| IpsContig11 | 4113337 | 1 | G/C | CDS |
| IpsContig11 | 5012933 | 1 | G/A | intron |
| IpsContig11 | 5280099 | 1 | G/A | intergenic |
| IpsContig12 | 315676 | 1 | C/G | intron |
| IpsContig12 | 1972885 | 1 | A/G | intron |
| IpsContig13 | 4228816 | 1 | C/T | intron |
| IpsContig13 | 4308495 | 1 | G/A | CDS |
| IpsContig14 | 1659465 | 1 | G/A | CDS |
| IpsContig16 | 422920 | 1 | T/A | 5UTR |
| IpsContig16 | 1329656 | 1 | T/A | intron |
| IpsContig23 | 123476 | 1 | G/A | CDS |
| IpsContig25 | 881426 | 1 | G/C | 3UTR |
| IpsContig27 | 102302 | 1 | C/T | CDS |
| IpsContig35 | 704409 | 1 | A\|T | intergenic |
| IpsContig35 | 704423 | 1 | A\|T | intergenic |
| IpsContig35 | 1066534 | 1 | C/T | intron |
| IpsContig66 | 179657 | 1 | T/A | intergenic |
| IpsContig66 | 179681 | 1 | A/T | intergenic |
| IpsContig88 | 182274 | 1 | C/G | intergenic |

**Table S3.** DNMs obtained from the pipeline using recalibrated alignment files.

| Contig | Position | Number of individuals | Reference / Mutated | Region |
|---|---|---|---|---|
| IpsContig1 | 1984435 | 1 | C/T | intron |
| IpsContig1 | 6705971 | 1 | C/G | intron |
| IpsContig1 | 10124752 | 1 | G/A | intergenic |
| IpsContig1 | 11819522 | 1 | C/A | intergenic |
| IpsContig1 | 15846058 | 1 | T/C | intron |
| IpsContig1 | 16207793 | 1 | T/C | intron |
| IpsContig2 | 768925 | 4 | T/G | intron |
| IpsContig2 | 3448198 | 1 | G/A | intergenic |
| IpsContig2 | 8596357 | 1 | A/G | intergenic |
| IpsContig2 | 12444526 | 1 | G/A | intron |
| IpsContig2 | 12946877 | 1 | C/T | CDS |
| IpsContig3 | 3504700 | 1 | C/A | CDS |
| IpsContig4 | 8042684 | 1 | A/G | CDS |
| IpsContig4 | 12298366 | 1 | C/T | intron |
| IpsContig5 | 1965670 | 1 | C/T | CDS |
| IpsContig5 | 2867757 | 1 | G/A | CDS |
| IpsContig5 | 4136305 | 1 | G/C | intron |
| IpsContig5 | 7634356 | 1 | T/G | CDS |
| IpsContig5 | 7787941 | 1 | G/A | intron |
| IpsContig5 | 9949563 | 1 | G/A | intron |
| IpsContig6 | 6058328 | 1 | G/A | CDS |
| IpsContig7 | 1516709 | 1 | C/T | intron |
| IpsContig7 | 7553926 | 2 | T/C | intron |
| IpsContig8 | 2060895 | 1 | G/C | intron |
| IpsContig8 | 4996117 | 1 | C/T | CDS |
| IpsContig8 | 7321227 | 1 | G/T | intergenic |
| IpsContig9 | 541132 | 1 | C/T | 3UTR |
| IpsContig9 | 3271799 | 1 | T/G | intergenic |
| IpsContig9 | 6858562 | 1 | C/T | intergenic |
| IpsContig10 | 4385976 | 1 | G/T | intron |
| IpsContig11 | 4113337 | 1 | G/C | CDS |
| IpsContig11 | 5012933 | 1 | G/A | intron |
| IpsContig11 | 5280099 | 1 | G/A | intergenic |
| IpsContig12 | 315676 | 1 | C/G | intron |
| IpsContig12 | 1972885 | 1 | A/G | intron |
| IpsContig13 | 4228816 | 1 | C/T | intron |
| IpsContig13 | 4308495 | 1 | G/A | CDS |
| IpsContig14 | 1659465 | 1 | G/A | CDS |
| IpsContig16 | 422920 | 1 | T/A | 5UTR |
| IpsContig16 | 1329656 | 1 | T/A | intron |
| IpsContig23 | 123476 | 1 | G/A | CDS |
| IpsContig25 | 881426 | 1 | G/C | 3UTR |
| IpsContig27 | 102302 | 1 | C/T | CDS |
| IpsContig35 | 704409 | 1 | A\|T | intergenic |
| IpsContig35 | 704423 | 1 | A\|T | intergenic |
| IpsContig35 | 1066534 | 1 | C/T | intron |
| IpsContig66 | 179657 | 1 | T/A | intergenic |
| IpsContig66 | 179681 | 1 | A/T | intergenic |
| IpsContig88 | 182274 | 1 | C/G | intergenic |
